# Insecticide Susceptibility and Species Composition of Arboviral Mosquito Vectors in Gombe, Northeastern Nigeria

**DOI:** 10.64898/2026.12.28.777239

**Authors:** Nura Abubakar, Sulaiman Hamidu Kwairanga, Muhammad Mahe Mukhtar

## Abstract

Insecticide resistance threatens mosquito control, yet insecticide resistance/susceptibility profiles for arboviral vectors in northeastern Nigeria remain limited. We evaluated insecticide susceptibility of *Aedes aegypti* and the *Culex pipiens* complex from Gombe, Nigeria, and characterized the species composition of the latter. Adult female mosquitoes were exposed to permethrin, deltamethrin, dichlorodiphenyltrichloroethane (DDT), and dieldrin using a WHO tube bioassay. Mosquito knockdown was monitored over 60 min, and mortality was assessed after 24 h. The *Cx. pipiens* complex was resistant to permethrin, deltamethrin, and DDT, whereas *A. aegypti* was resistant to deltamethrin and possibly resistant to permethrin and DDT. Dieldrin produced the highest mortality in both taxa and was the only insecticide meeting susceptibility criteria in *A. aegypti*. DDT mortality was significantly lower in the *Cx. pipiens* complex than in *A. aegypti* (*P* = 0.047). Of twenty-three genotyped *Cx. pipiens* complex samples, 69.6% were identified as *Cx. quinquefasciatus* and 30.4% as putative *Cx. quinquefasciatus* × *Cx. pipiens* hybrids. Putative hybrids were more frequent among permethrin-resistant mosquitoes (*P* = 0.028) than among susceptible ones, although hybrid ancestry remains unconfirmed. These findings provide a local reference for insecticide resistance monitoring and surveillance of arboviral vectors in northeastern Nigeria.

## 1. Introduction

Arboviral diseases remain important public health concerns in Nigeria. Infections involving arboviruses, including dengue, yellow fever, Zika, and West Nile viruses, have been reported in humans and/or animals across the country, including northeastern Nigeria [1 – 4]. Recurring yellow fever outbreaks and evidence of West Nile virus circulation highlight the need to monitor mosquito populations involved in arbovirus transmission [3 – 8].

Mosquito control remains the primary strategy for preventing arboviral infection, particularly where vaccines or specific antiviral treatments are unavailable [9]. *Aedes aegypti* is the major vector of yellow fever, dengue, chikungunya, and Zika viruses. In contrast, members of the *Culex pipiens* complex are involved in the transmission of West Nile virus and several other pathogens [3,6,8,10]. Public health insecticides are widely used in mosquito control interventions, such as long-lasting insecticidal nets and indoor residual spraying [11 – 12].

However, the development of resistance against insecticides by mosquito populations threatens the effectiveness of these interventions. Resistance to pyrethroids and other insecticide classes has been documented in several Nigerian mosquito populations, including *Ae. aegypti* and *Cx. quinquefasciatus* [13 – 16]. Although resistance surveillance has extensively addressed malaria vectors [17], susceptibility data for arboviral vectors remain comparatively limited, particularly in northeastern Nigeria.

Gombe State lies within the Sudan savanna zone of northeastern Nigeria, where arboviral infections have been reported [5,6,18]. Previous studies in Gombe have assessed the susceptibility of *Cx. quinquefasciatus* to selected insecticides [19] and reported DDT resistance in *Ae. aegypti* [13]. However, the susceptibility of both mosquito groups to multiple pyrethroid and organochlorine insecticides remains incompletely understood. Moreover, the species composition of the local *Cx. pipiens* complex remains poorly characterized.

Identifying members of the *Cx. pipiens* complex is important because closely related species differ in ecology, host preference, and vector competence [10,20]. Their morphological similarities, especially among adult females, make reliable species identification difficult. Molecular assays based on polymorphisms within the acetylcholinesterase-2 (*ace-2*) locus distinguish members of the complex and identify banding patterns consistent with hybrids [21– 22].

This study assessed the susceptibility of *Ae. aegypti* and the *Cx. pipiens* complex collected in Gombe to permethrin, deltamethrin, DDT, and dieldrin using WHO tube bioassays. We also examined the species composition of *Cx. pipiens* complex using an *ace-2* multiplex PCR. The findings provide additional local evidence on insecticide resistance and Culex species composition for future surveillance and vector control planning in northeastern Nigeria.

## 2. Materials and Methods

### 2.1 Study Area and Mosquito Collection

Mosquito larvae and pupae were collected from natural and artificial breeding sites within Gombe metropolis, northeastern Nigeria (10°15′N, 11°10′E) between September and October 2021. We sampled sites along Gombe State University and Bypass Road, Gombe. We collected immature mosquitoes from water-holding containers and other breeding habitats using ladles and plastic pipettes, then transported them to the laboratory for rearing. Mosquitoes were reared under standard insectary conditions (25–28 °C). Larvae were maintained on brewer’s yeast tablets. Emerged adults were supplied with 10% sucrose solution. Non-blood-fed females aged 3–5 days were used for insecticide susceptibility assays.

### 2.2 Mosquito Identification

Mosquito larvae and pupae were initially identified as Aedes and Culex at the breeding sites before collection. Adult mosquitoes were identified morphologically using standard taxonomic keys. *Ae. aegypti* was distinguished based on characteristic white lyre-shaped markings on the thorax, whereas members of the *Cx. pipiens* complex were identified using established Culicidae identification keys [10, 22 – 24].

### 2.3 WHO Insecticide Susceptibility Bioassays

Insecticide susceptibility was assessed using WHO tube bioassays following standard procedures [11]. Approximately 19–25 non-blood-fed adult female mosquitoes aged 3 – 5 days were introduced into exposure tubes containing insecticide-treated papers. Four insecticides representing pyrethroid and organochlorine classes were evaluated: permethrin (0.75%), deltamethrin (0.05%), dichlorodiphenyltrichloroethane (DDT; 4%), and dieldrin (4%).

Mosquitoes were exposed for 60 min, and knockdown was recorded at 0, 15, 30, 45, and 60 min. After exposure, mosquitoes were transferred to holding tubes with 10% sucrose solution and maintained for 24 h before mortality assessment. Control groups were exposed to untreated papers under identical conditions. Each insecticide was evaluated using 3–6 replicate tubes.

Susceptibility status was interpreted according to WHO criteria as susceptible (98–100% mortality), possible resistance (90–97% mortality), or resistant (<90% mortality) [11]. Control mortality remained below 5%; therefore, Abbott’s correction was not required [25].

### 2.4 Knockdown Analysis

Knockdown responses were recorded throughout the 60-min exposure period. Knockdown times required to affect 50% and 95% of the exposed population (KDT_50_ and KDT_95_, respectively) were estimated by probit analysis [26].

### 2.5 DNA Extraction and Molecular Identification

A subset of morphologically identified members of the *Cx. pipiens* complex representing resistant and susceptible phenotypes was selected following WHO bioassays. Genomic DNA was extracted from individual mosquitoes using a modified Livak protocol [27].

Species identification was performed using the multiplex PCR assay of Smith and Fonseca [21], which targets polymorphisms within the second intron of the *ace-2* locus. PCR reactions were performed in a final volume of 15 μL containing 1 μL genomic DNA, 1.5 μL 10× reaction buffer, 0.75 μL MgCl_2_ (1.25 mM), 0.15 μL dNTP mix (0.25 mM), 0.12 μL Taq DNA polymerase, and 0.5 μL of each primer. Amplification conditions consisted of an initial denaturation at 95°C for 5 min, followed by 35 cycles of 94°C for 30 s, 57°C for 30 s, and 72°C for 1 min, with a final extension at 72°C for 10 min.

The primer sequences used were ACEaus -CTTGTGGTGATTTAGTTGTTCGG, ACEquin - CCTTCTTGAATGGCTGTGGCA, ACEpall -ATGGTGGAGACGCATGACG, ACEpip - GGAAACAACGACGTATGTACT, ACEtorr -TGCCTGTGCTACCAGTGATGTT, and B1246s -TGGAGCCTCCTCTTCACGG [21]. PCR products were separated on 1.5% agarose gels stained with ethidium bromide and visualized under ultraviolet illumination. Species assignments were based on diagnostic fragment sizes reported for the assay.

### 2.6 Statistical Analysis

Mortality responses were analysed at the replicate level. Mortality (%) was calculated for each replicate as the proportion of mosquitoes dead 24 h after exposure. Differences in mortality between *Ae. aegypti* and the *Cx. pipiens* complex were evaluated separately for each insecticide using two-sided Mann–Whitney U tests. To account for multiple comparisons across insecticides, *P*-values were adjusted using the Holm correction method. Mortality values are presented as mean ± standard deviation (SD).

Associations between PCR genotype category (*Cx. quinquefasciatus* or putative *Cx. quinquefasciatus × Cx. pipiens* hybrid) and resistance phenotype (resistant or susceptible) were evaluated using Fisher’s exact test.

All statistical analyses were performed in Microsoft Excel for Mac (version 16.118.1; Microsoft Corporation, USA) and Google Colaboratory (https://colab.research.google.com/), and statistical significance was assessed at α = 0.05.

## 3. Results

### 3.1 Insecticide Susceptibility of Ae. aegypti and the Cx. pipiens Complex

To determine the susceptibility status of multiple insecticides, field-collected larvae/pupae were reared, and a total of 463 *Ae. aegypti* and 505 *Cx. pipiens* complex adult females were evaluated using WHO tube bioassays. Results were interpreted according to WHO susceptibility classifications and assigned according to 24 h mortality rates: susceptible (98– 100%), possible resistance (90–97%), and resistant (<90% mortality). Mortality varied among insecticides and between mosquito taxa (Fig. 1; Table 1). In *A. aegypti*, mortality following exposure to permethrin, deltamethrin, and DDT did not meet the WHO susceptibility threshold. Deltamethrin produced the lowest mortality (78.67%), followed by permethrin (93.07%) and DDT (95.87%), whereas dieldrin produced the highest mortality (98.36%) and was the only insecticide for which the population met WHO susceptibility criteria. Based on WHO classifications, the population was resistant to deltamethrin, possibly resistant to permethrin and DDT, and susceptible to dieldrin. Similarly, the *C. pipiens* complex exhibited reduced susceptibility to all insecticides tested. DDT produced the lowest mortality (80.39%), followed by deltamethrin (85.15%) and permethrin (89.11%), while dieldrin produced the highest mortality (97.03%). The population was classified as resistant to permethrin, deltamethrin, and DDT, and as possibly resistant to dieldrin.

**Table 1.** Insecticide susceptibility, knockdown times (KDT50 and KDT95) for *Ae. aegypti* and the *Cx. pipiens* complex collected in Gombe, northeastern Nigeria. Mosquitoes were evaluated using WHO tube bioassays with pyrethroid and organochlorine insecticides. KDT50 and KDT95 values were estimated by probit analysis and represent the predicted time required to knock down 50% and 95% of exposed mosquitoes, respectively.

| **Taxon** | **Insecticide** | **Tested<br>(*n*)** | **KDT<sub>50</sub><br>(min)** | **KDT<sub>95</sub><br>(min)** |
|---|---|---|---|---|
| *Aedes aegypti* | Permethrin | 101 | 25.96 | 49.79 |
|  | Deltamethrin | 60 | 40.78 | 79.5 |
|  | DDT | 121 | 57.22 | 96.9 |
|  | Dieldrin | 61 | 24.0 | 54.14 |
| *Culex pipiens* complex | Permethrin | 101 | 45.21 | 87.34 |
|  | Deltamethrin | 101 | 31.11 | 82.55 |
|  | DDT | 102 | 40.15 | 88.17 |
|  | Dieldrin | 101 | 37.28 | 75.47 |

KDT50 and KDT95 indicate the estimated time (min) required to knock down 50% and 95% of the exposed mosquito population, respectively.

**Fig. 1.**
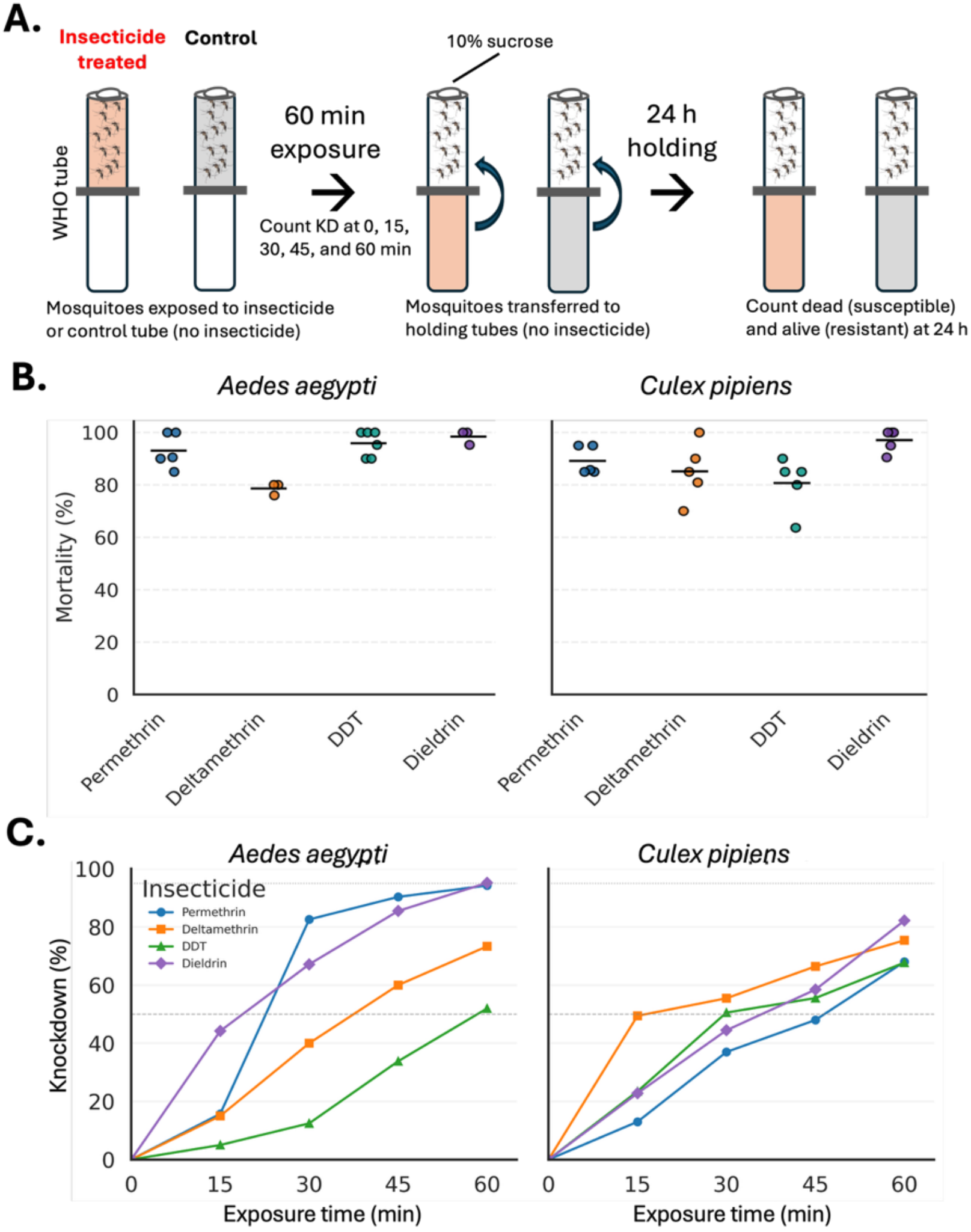
Insecticide susceptibility of *Ae. aegypti* and the *Culex pipiens* complex to pyrethroid and organochlorine insecticides. **(A)** Schematic overview of the WHO tube bioassay. Adult female mosquitoes were exposed to insecticide-treated papers for 60 min, and knockdown was recorded at 0, 15, 30, 45, and 60 min. Following exposure, mosquitoes were transferred to holding tubes, provided with 10% sucrose solution, and scored as dead or alive after 24 h. Each insecticide was evaluated using 3–6 replicate tubes containing 19–22 mosquitoes per replicate. **(B)** Mortality (%) of *Ae. aegypti* (left) and the *Cx. pipiens* complex (right) 24 h after exposure to permethrin, deltamethrin, DDT, and dieldrin. Each dot represents an individual replicate tube, and horizontal bars indicate the mean mortality. **(C)** Knockdown (%) of *Ae. aegypti* and the *Cx. pipiens* complex during the 60-min exposure period. Points represent mean knockdown percentages of 3 – 6 mosquito replicate tubes.

Mortality responses were generally comparable between *A. aegypti* and the *C. pipiens* complex for permethrin, deltamethrin, and dieldrin (Mann-Whitney tests with Holm correction, adjusted *P* > 0.05 for all comparisons). In contrast, mortality following DDT exposure was significantly lower in the *C. pipiens* complex (80.73 ± 10.19%) than in *A. aegypti* (95.87 ± 4.91%) (adjusted *P* = 0.047).

Knockdown responses increased with exposure duration for all insecticides (Fig. 1C). In *A. aegypti*, dieldrin produced the shortest estimated KDT_50_ (24.0 min), whereas DDT produced the longest KDT_50_ (57.22 min). In the *C. pipiens* complex, permethrin produced the longest KDT_50_ (45.21 min), while deltamethrin produced the shortest KDT_50_ (31.11 min) (Table 1).

### 3.2 Species Composition of the Cx. pipiens Complex

Mosquitoes were initially identified morphologically as *Cx. pipiens* complex. To further characterize members of the *Cx. pipiens* complex, the second intron of the *ace-2* locus was amplified using the multiplex PCR assay of Smith and Fonseca [21]. The assay generated species-specific fragments that enabled discrimination between *Cx. quinquefasciatus* and putative *Cx. quinquefasciatus × Cx. pipiens* hybrids.

We selected 34 mosquitoes representing resistant (n = 15) and susceptible (n = 19) phenotypes to permethrin for molecular characterization. We obtained diagnostic amplification products from 23 samples, including 11 resistant and 12 susceptible mosquitoes. The remaining 11 samples did not yield interpretable amplification products and were excluded from subsequent analyses (Fig. S1).

Genotyped samples displayed three banding patterns (Fig. 2A and S1). The first consisted of a single 274 bp fragment consistent with *Cx. quinquefasciatus*. The second consisted of both 274 bp and approximately 610 bp fragments, consistent with putative *Cx. quinquefasciatus × Cx. pipiens* hybrids. The third consisted of the same two fragments together with an additional band of approximately 350 bp. Because similar nonspecific amplification products have been reported for the *ace-2* assay, we grouped samples exhibiting this pattern with the putative hybrid category for subsequent analyses.

**Fig. 2.**
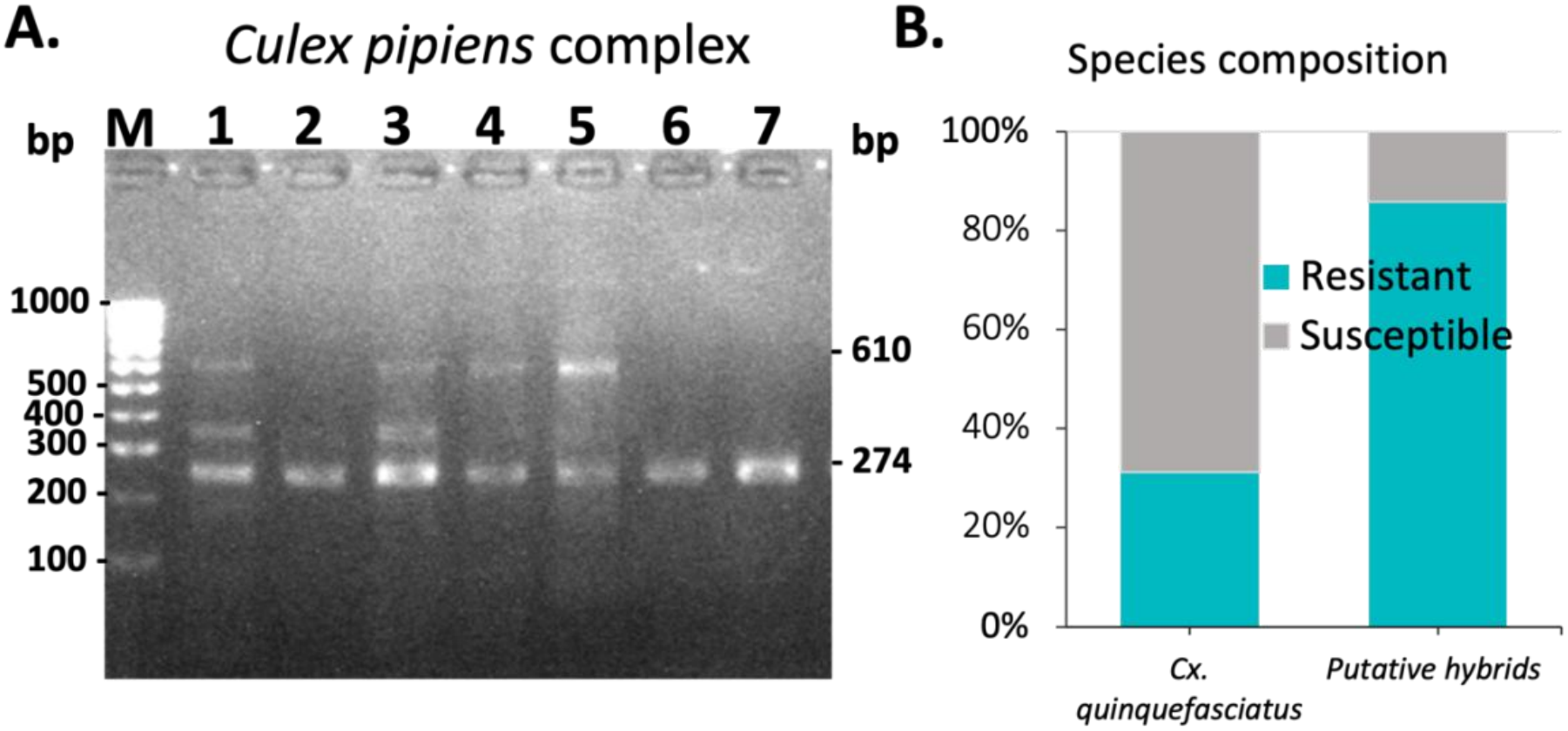
Molecular characterization of members of the *Culex pipiens* complex using the acetylcholinesterase-2 (*ace-2*) multiplex PCR assay. **(A)** Representative agarose gel showing PCR amplification of the second intron of the *ace-2* locus. Genomic DNA extracted from morphologically identified members of the *Cx. pipiens* complex was amplified using species-specific primers described by Smith and Fonseca [21]. Lane M, HyperLadder 100bp DNA ladder (Bioline, 100 – 1013bp); lanes 2, 6, and 7 show the diagnostic 274-bp fragment consistent with *Cx. quinquefasciatus*; lanes 1, 3, 4, and 5 show both the 274-bp and approximately 610-bp fragments and were classified as putative *Cx. quinquefasciatus × Cx. pipiens* hybrids. Additional bands observed in some samples between 274 and 610 bp are consistent with previously reported non-specific amplification products associated with this assay. Thirty-four mosquitoes representing susceptible and resistant to permethrin were selected for molecular analysis, of which 23 produced interpretable amplification products. **(B)** Distribution of genotype categories among successfully genotyped mosquitoes (*n* = 23). Of 12 susceptible mosquitoes, 11 (91.7%) were identified as *Cx. quinquefasciatus* and one (8.3%) as a putative hybrid. Of 11 resistant mosquitoes, five (45.5%) were identified as *Cx. quinquefasciatus* and six (54.5%) as putative hybrids. Genotype frequencies differed between resistant and susceptible groups (Fisher’s exact test, *P* = 0.028).

Among the successfully genotyped mosquitoes, 16 of 23 samples (69.6%) yielded the diagnostic 274 bp fragment consistent with *Cx. quinquefasciatus*, whereas seven of 23 samples (30.4%) exhibited the hybrid banding pattern (Fig. 2A and S1). No sample displaying only the 610 bp fragment characteristic of *Cx. pipiens* was detected.

In susceptible mosquitoes, 11 of 12 samples (91.7%) were identified as *Cx. quinquefasciatus*, and one sample (8.3%) was classified as a putative hybrid. In contrast, six of eleven resistant mosquitoes (54.5%) were classified as putative hybrids, whereas five (45.5%) were identified as *Cx. quinquefasciatus*. Genotype categories differed between resistant and susceptible groups (Fisher’s exact test, *P* = 0.028), with putative hybrids occurring more frequently among resistant mosquitoes in the genotyped subset.

## 4. Discussion

This study found resistance to multiple insecticides in *Ae. aegypti* and members of the *Cx. pipiens* complex collected in Gombe, northeastern Nigeria. Previous studies in Gombe have reported insecticide susceptibility in these mosquitoes, but their responses to different insecticides and the species composition of *Cx. pipiens* complex remain poorly documented.

Here, we examined the susceptibility status of both mosquito groups to four insecticides and identified *Cx. quinquefasciatus* and putative hybrids within the complex. The findings provide information needed to interpret local vector resistance patterns and guide subsequent surveillance and resistance-monitoring programs.

A notable finding was reduced DDT efficacy against both mosquito taxa. DDT produced the lowest mortality and knockdown responses in the *Cx. pipiens* complex and remained below the susceptibility threshold in *A. aegypti*. Furthermore, mortality following DDT exposure was significantly lower in the *Cx. pipiens* complex than in *A. aegypti*, indicating a stronger DDT-resistant phenotype in the local *Culex* population. Similar observations have been reported from Gombe [13,19] and other regions of Nigeria [28,29], suggesting that organochlorine resistance remains widespread despite the withdrawal of DDT from public health use. Persistence of this phenotype may reflect historical selective pressure, cross-resistance mechanisms, or continued exposure to related compounds in agricultural environments. Although the present study did not investigate resistance mechanisms, the results indicate that DDT is unlikely to control these vector populations.

Pyrethroid susceptibility was also reduced in both mosquito taxa. This finding has practical significance because pyrethroids remain the most widely used insecticide class in long-lasting insecticidal nets and several vector control interventions. While the current study did not specifically evaluate intervention effectiveness, the observed mortality levels suggest that resistance monitoring should not be limited to malaria vectors alone. Surveillance of arboviral vectors is important, especially in regions where multiple mosquito-borne diseases are reported, and vector control measures are often shared across programs.

Molecular analysis identified predominantly *Cx. quinquefasciatus*, alongside a smaller proportion of putative *Cx. quinquefasciatus* × *Cx. pipiens* hybrids, but no *Cx. pipiens*-only genotype. The predominance of *Cx. quinquefasciatus* is consistent with its widespread occurrence in tropical African settlements, where artificial breeding habitats favour its development [30]. Although both parental taxa have been reported in southwestern Nigeria [31– 32], the absence of *Cx. pipiens* among the 23 successfully genotyped mosquitoes may reflect its lower local abundance or limited sampling rather than its absence from Gombe.

The association between putative hybrid genotypes and insecticide survival suggests that resistance may not be distributed uniformly within the *Cx. pipiens* complex. Although genetic introgression between these taxa was documented elsewhere [33], whether it contributes to resistance in Gombe remains unresolved. Confirming this relationship requires independent identification of hybrid ancestry and comparisons of resistance within individual insecticide treatments.

This study provides local data on insecticide susceptibility of arboviral vectors and species composition of the *Culex pipiens* complex in Gombe, northeastern Nigeria. The findings offer a reference for future comparisons of resistance patterns and species distribution. Broader geographical and longitudinal surveillance, supported by molecular investigation of resistance mechanisms, is needed to establish how these patterns change over time and inform local vector control decisions.

## Author contributions

**NA**: Conceptualization, writing—original draft preparation, methodology, software, validation, investigation, data curation, project administration, visualization, formal analysis. **SHK**: formal analysis, software, methodology, writing—review and editing. **MMM**: investigation, methodology, writing—review and editing, formal analysis.

## Supplementary materials

The following supporting information can be found in Fig. S1: Gel pictures for *ace-2* genotyping. Table S1: Mortality and knockdown raw data.

