## Supplementary material for "Insecticide Susceptibility and Species Composition of Arboviral Mosquito Vectors in Gombe, Northeastern Nigeria": Fig. S1

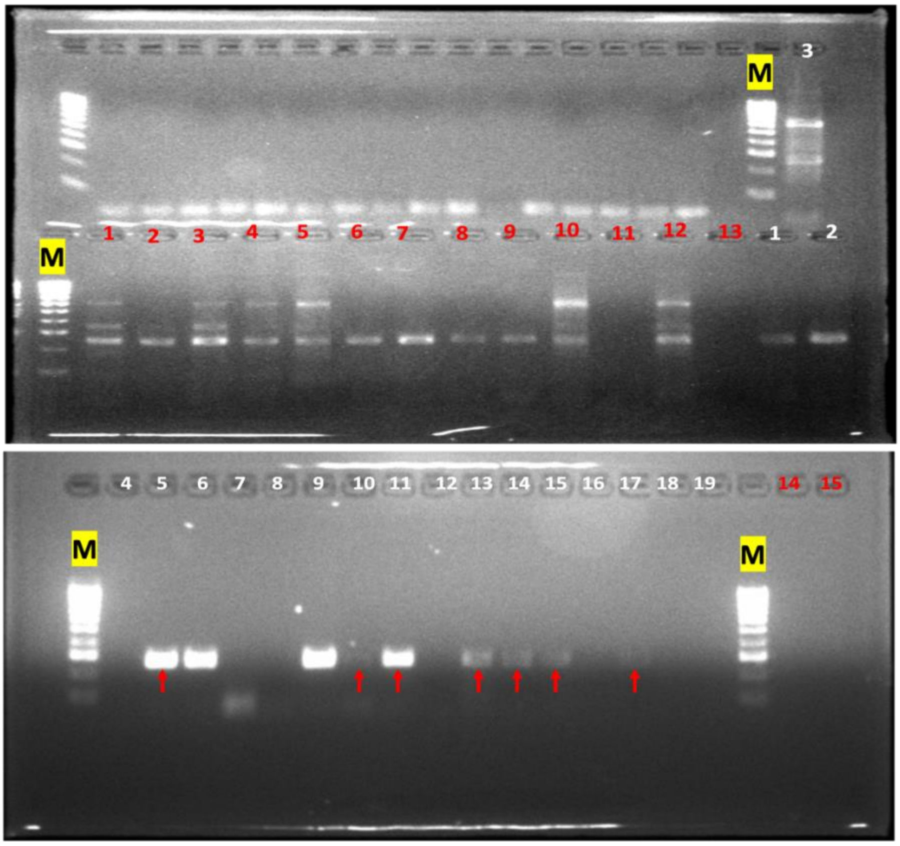


Fig. S1. Molecular characterization of members of the *Culex pipiens* complex using the acetylcholinesterase-2 (*ace-2*) multiplex PCR assay. Agarose gel showing PCR amplification of the second intron of the *ace-2* locus. Genomic DNA extracted from morphologically identified members of the *Cx. pipiens* complex was amplified using species-specific primers described by Smith and Fonseca [21]. Thirty-four mosquitoes, representing both susceptible and resistant to permethrin, were selected for molecular analysis, of which 23 produced interpretable amplification products. Red numbering represents resistant (1 – 15), whereas white numbering shows susceptible mosquito samples (1 – 19). Lane M, HyperLadder 100 bp DNA ladder (Bioline, 100 – 1013bp). In the resistant (upper panel), lanes 2, 6, 7, 8, and 9 show the diagnostic 274 bp fragment consistent with *Cx. quinquefasciatus*; lanes 1, 3, 4, 5, 10, and 12 show both the 274 bp and approximately 610 bp fragments and were classified as putative *Cx. quinquefasciatus* × *Cx. pipiens* hybrids. Additional bands observed in some samples between 274 and 610 bp are consistent with previously reported non-specific amplification products associated with this assay and, as such, were grouped as putative *Cx. quinquefasciatus* × *Cx. pipiens* hybrids.
