## Supplementary material for "Insecticide Susceptibility and Species Composition of Arboviral Mosquito Vectors in Gombe, Northeastern Nigeria": Table S1

| Location | Spp | Insecticide | Family_of_Ins | KD 0min | KD 15min | KD 30min | KD 45min | KD 60min | Dead_24hr | Alive_24hr | total |
|---|---|---|---|---|---|---|---|---|---|---|---|
| Gombe | Aedes aegyptia | Permethrin | Pyrethroid | 0 | 3 | 20 | 20 | 20 | 17 | 3 | 20 |
| Gombe | Aedes aegyptia | Permethrin | Pyrethroid | 0 | 1 | 20 | 20 | 20 | 20 | 0 | 20 |
| Gombe | Aedes aegyptia | Permethrin | Pyrethroid | 0 | 2 | 19 | 19 | 20 | 20 | 0 | 20 |
| Gombe | Aedes aegyptia | Permethrin | Pyrethroid | 0 | 6 | 9 | 14 | 16 | 19 | 2 | 21 |
| Gombe | Aedes aegyptia | Permethrin | Pyrethroid | 0 | 4 | 15 | 18 | 19 | 18 | 2 | 20 |
| Gombe | Aedes aegyptia | DDT | Organoclorine | 0 | 3 | 6 | 10 | 12 | 20 | 0 | 20 |
| Gombe | Aedes aegyptia | DDT | Organoclorine | 0 | 3 | 5 | 10 | 13 | 20 | 0 | 20 |
| Gombe | Aedes aegyptia | DDT | Organoclorine | 0 | 0 | 2 | 5 | 7 | 18 | 2 | 20 |
| Gombe | Aedes aegyptia | DDT | Organoclorine | 0 | 0 | 1 | 9 | 13 | 20 | 1 | 21 |
| Gombe | Aedes aegyptia | DDT | Organoclorine | 0 | 0 | 0 | 1 | 7 | 18 | 2 | 20 |
| Gombe | Aedes aegyptia | DDT | Organoclorine | 0 | 0 | 1 | 6 | 11 | 20 | 0 | 20 |
| Gombe | Culex pipiens | Permethrin | Pyrethroid | 0 | 1 | 4 | 7 | 11 | 19 | 1 | 20 |
| Gombe | Culex pipiens | Permethrin | Pyrethroid | 0 | 4 | 7 | 8 | 14 | 17 | 3 | 20 |
| Gombe | Culex pipiens | Permethrin | Pyrethroid | 0 | 6 | 7 | 12 | 16 | 18 | 3 | 21 |
| Gombe | Culex pipiens | Permethrin | Pyrethroid | 0 | 2 | 12 | 13 | 15 | 19 | 1 | 20 |
| Gombe | Culex pipiens | Permethrin | Pyrethroid | 0 | 0 | 7 | 8 | 12 | 17 | 3 | 20 |
| Gombe | Culex pipiens | Dielderin | Organoclorine | 0 | 2 | 6 | 7 | 14 | 19 | 1 | 20 |
| Gombe | Culex pipiens | Dielderin | Organoclorine | 0 | 6 | 7 | 13 | 17 | 19 | 0 | 19 |
| Gombe | Culex pipiens | Dielderin | Organoclorine | 0 | 4 | 13 | 13 | 16 | 20 | 0 | 20 |
| Gombe | Culex pipiens | Dielderin | Organoclorine | 0 | 8 | 12 | 17 | 20 | 21 | 0 | 21 |
| Gombe | Culex pipiens | Dielderin | Organoclorine | 0 | 3 | 7 | 9 | 16 | 19 | 2 | 21 |
| Gombe | Aedes aegyptia | Deltamethrin | Pyrethroid | 0 | 7 | 11 | 16 | 19 | 20 | 5 | 25 |
| Gombe | Aedes aegyptia | Deltamethrin | Pyrethroid | 0 | 2 | 11 | 17 | 19 | 20 | 5 | 25 |
| Gombe | Aedes aegyptia | Deltamethrin | Pyrethroid | 0 | 1 | 8 | 11 | 17 | 19 | 6 | 25 |
| Gombe | Aedes aegyptia | Dielderin | Organoclorine | 0 | 7 | 14 | 19 | 20 | 20 | 0 | 20 |
| Gombe | Aedes aegyptia | Dielderin | Organoclorine | 0 | 10 | 12 | 18 | 19 | 20 | 0 | 20 |
| Gombe | Aedes aegyptia | Dielderin | Organoclorine | 0 | 10 | 15 | 15 | 19 | 20 | 1 | 21 |
| Gombe | Culex pipiens | Deltamethrin | Pyrethroid | 0 | 0 | 5 | 9 | 15 | 20 | 0 | 20 |

| | | | | | | | | | | | |
|---|---|---|---|---|---|---|---|---|---|---|---|
| Gombe | Culex pipiens | Deltamethrin | Pyrethroid | 0 | 12 | 11 | 12 | 13 | 17 | 4 | 21 |
| Gombe | Culex pipiens | Deltamethrin | Pyrethroid | 0 | 18 | 17 | 19 | 19 | 18 | 2 | 20 |
| Gombe | Culex pipiens | Deltamethrin | Pyrethroid | 0 | 12 | 14 | 15 | 16 | 14 | 6 | 20 |
| Gombe | Culex pipiens | Deltamethrin | Pyrethroid | 0 | 8 | 9 | 12 | 13 | 17 | 3 | 20 |
| Gombe | Culex pipiens | DDT | Organoclorine | 0 | 2 | 4 | 6 | 12 | 18 | 2 | 20 |
| Gombe | Culex pipiens | DDT | Organoclorine | 0 | 4 | 6 | 8 | 15 | 17 | 3 | 20 |
| Gombe | Culex pipiens | DDT | Organoclorine | 0 | 6 | 16 | 16 | 14 | 14 | 8 | 22 |
| Gombe | Culex pipiens | DDT | Organoclorine | 0 | 10 | 10 | 10 | 12 | 16 | 4 | 20 |
| Gombe | Culex pipiens | DDT | Organoclorine | 0 | 2 | 16 | 17 | 16 | 17 | 3 | 20 |
